# Measurement allocation and limits of transfer in cross-study single-cell perturbation prediction

**DOI:** 10.64898/2026.12.03.771076

**Authors:** Ting-He Zhang, Yutong Li, Jiawen Liu, Hou Wang, Xiaoqi Sheng, Hongmin Cai

## Abstract

Predicting transcriptional responses to genetic perturbations in new cellular contexts or for unmeasured targets is central to virtual-cell modeling. Here we analyzed harmonized single-cell Perturb-seq screens from independent studies under study-family holdout (Context-OOD), global target holdout (Target-OOD) and their combination (Double-OOD) to determine what transfers from existing measurements and where additional measurements improve prediction. Across held-out study families, a source-scaled mean of measured same-target responses provided a strong baseline that learned models did not consistently outperform. In X-Atlas, finite-cell sampling accounted for an estimated 64% of measured response energy, and the unperturbed-cell features we tested did not reliably predict the response scale required in each query context. At 32 reference cells per target, distributing measurements across four donor contexts improved both response accuracy and target discrimination relative to concentrating them in one. In X-Atlas, profiling eight local anchor perturbations at 32 cells each in every query context recovered 78% of the gain over the donor mean attainable by fitting a single scale to the held-out responses. In Double-OOD, allocating 4,096 cells to local anchors yielded higher response accuracy but slightly lower target discrimination than profiling the evaluation targets in reference contexts. In Target-OOD, gains from prior-informed models were concentrated among targets with reproducible responses, and the model that performed best on the development panel did not outperform a zero-response baseline on 7,323 out-of-panel targets from the same K562 genome-wide screen. The value of additional measurements therefore depends on existing perturbation evidence and on whether the goal is response accuracy or target discrimination.

## Introduction

A goal of virtual-cell modeling is to predict how a genetic perturbation will alter transcription in a cellular context where its effects have yet to be measured [1–3]. Pooled single-cell screens such as Perturb-seq can profile thousands of genetic targets in a single experiment [4–6], but genome-wide measurements remain unevenly distributed across cellular contexts [7, 8]. To fill these gaps, some prediction methods use unperturbed cell profiles to represent the query context [9], others use biological knowledge graphs to represent perturbations [10], and recent models combine both with responses measured in related contexts [11, 12]. Despite these advances in architectures and representations, it remains unclear how much information about the perturbation response can be recovered from available measurements and priors when the cellular context, the target, or both are absent from the reference screens.

Evaluating whether these models generalize is itself challenging. Even within a single screen, simple mean and linear baselines can match or outperform more complex models [13], and model rankings can shift when scoring emphasizes differentially expressed genes [14]. Transcriptional programs shared across perturbations can also account for much of the apparent accuracy [15, 16], allowing a prediction to approximate the average response while providing little information that distinguishes one target from another. At the same time, finite cell sampling limits the reproducibility of the measured responses themselves, setting an upper bound on explainable signal that varies widely across targets and screens [17, 18]. Assessing transfer therefore requires separating how closely a prediction matches the measured response from how well it distinguishes one perturbation from another, and interpreting both against measurement noise.

Transferring predictions to a new study compounds these challenges. Recent studies have distinguished shared transcriptional programs from perturbation-specific and context-dependent responses [16, 19]. However, the extent to which zero-shot cross-study prediction error reflects measurement noise or differences in response magnitude and gene-level response patterns remains incompletely understood, as does whether unperturbed control profiles can predict the required magnitude correction. When additional measurements are possible, experimental design frameworks can help determine how many cells to profile within a screen [17, 20], and partial screens in a new context have been used to fit cross-context transfer model [21]. Less is known about how to allocate additional measurements across targets and contexts to improve out-of-distribution prediction under a fixed cell budget. Depending on which responses are already available, additional cells can be spread across reference contexts or concentrated within one context, used to profile local anchor perturbations in the query context, or used to measure previously unprofiled targets in reference contexts [22]. Whether these allocations improve response accuracy and target discrimination to the same extent has not been systematically evaluated.

Here we harmonized single-cell genetic perturbation screens from independent studies to investigate cross-study prediction error and the predictive value of additional measurements. We evaluated three holdout settings (Fig. 1). Our core benchmark comprises six cellular contexts from three study families (Core-6), including two contexts from the X-Atlas screen [23]. Context-OOD excludes perturbed responses from the query study family while retaining same-target measurements from other families. Target-OOD holds out evaluation targets across all contexts while retaining measurements of other targets in the query context. Double-OOD combines both holdouts before any additional measurements are made. A source-scaled donor mean provided a strong zero-shot baseline across held-out study families. In X-Atlas, an oracle that fitted a single scale per query context reduced prediction error. Across our analyses, none of the tested control-derived features reliably estimated the required magnitude correction. At a fixed cell budget, distributing cells across reference contexts improved both response accuracy and target discrimination in Core-6, and a small panel of local anchors recovered most of the single-scale oracle gain in X-Atlas. Under Double-OOD, at a matched budget of 4,096 perturbed cells, local anchors improved response accuracy more than profiling the evaluation targets in reference contexts, which in turn gave slightly better target discrimination. In the Target-OOD development benchmark, gains from prior-driven prediction were concentrated among targets with reproducible responses. The best-performing model on this benchmark did not outperform zero prediction on out-of-panel targets from the same K562 genome-wide screen, none of which met the prespecified responsiveness threshold. Together, these results indicate that the value of additional measurements depends on the experimental evidence already available and on whether the objective is to improve response accuracy or to distinguish among perturbations.

**Fig. 1.**
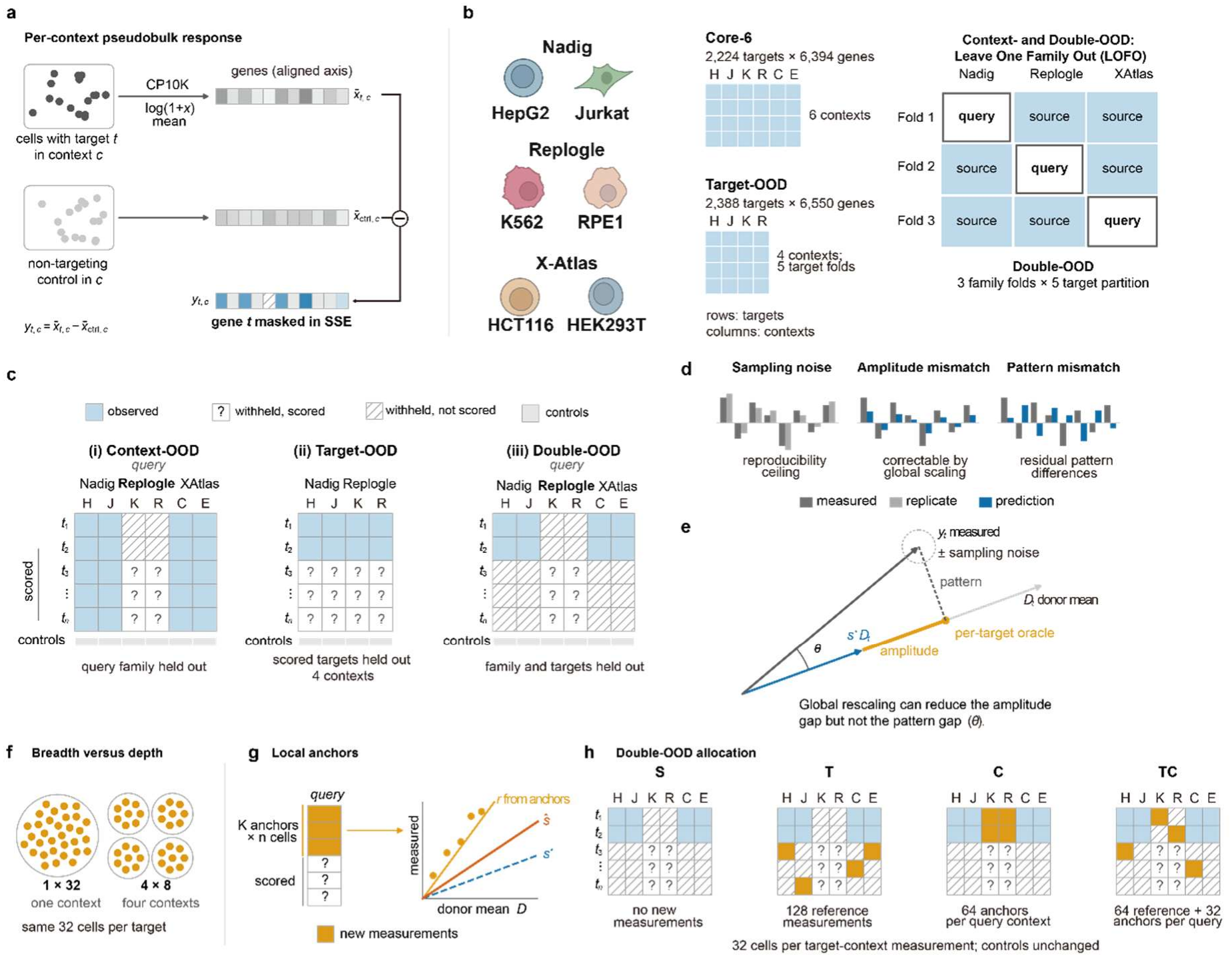
Information availability, limits of transfer and measurement allocation in cross-study perturbation prediction. a, Pseudobulk response for one target and context. Counts are normalized to 10,000 per cell (CP10K), transformed as log(1 + x) and averaged over cells on an aligned gene axis. The response y_t,c_ is the mean of cells with target t perturbed in context c minus the mean of non-targeting control cells in the same context. The perturbed gene is masked when computing the sum of squared errors (SSE). b, Study contexts and evaluation panels. The six Core-6 contexts come from three study families: Nadig (H, HepG2; J, Jurkat), Replogle (K, K562; R, RPE1) and X-Atlas (C, HCT116; E, HEK293T). Cell drawings are schematic. Context-OOD and Double-OOD leave one family out (LOFO): the held-out family is the query and the other two are the source. Double-OOD crosses the three family folds with five partitions of the targets, giving 15 folds. Target-OOD uses the four Nadig and Replogle contexts and five target folds. c, Information available in each setting, with Replogle as the example query family in (i) and (iii). Scored targets are t₃ to tₙ. (i) Context-OOD: the query family has no perturbation responses, but the scored targets are measured in other families. (ii) Target-OOD: the scored targets are withheld in all four contexts, but other targets are available. (iii) Double-OOD: the query family has no perturbation responses, and the scored targets are withheld in every context. Withheld responses exist in the data but are masked. The control row shows which controls exist, not which methods use them. d, Three limits on prediction, drawn as schematic response profiles across genes. Sampling noise makes two measurements of the same response differ, which sets a reproducibility ceiling. Global scaling can correct an amplitude mismatch but not a pattern mismatch. e, The same limits drawn as schematic vectors. The measured response yₜ carries sampling noise (dashed circle). The prediction s*Dₜ is the donor mean Dₜ multiplied by a scale s* fitted without query data. The per-target oracle is the projection of yₜ onto the direction of Dₜ. One global scale is shared by all targets, so it can reduce the amplitude gap but does not reach the oracle for every target. The angle θ is the pattern gap. f, Breadth versus depth. For each target, the same 32 cells are measured in one donor context (1 × 32) or divided equally among four donor contexts (4 × 8). Dots are cells. g, Local anchors. K anchor targets, each measured with n cells in the query context, give an anchor scale r. The predictor S₁ uses the shrunk scale ŝ = (1 − λ)s* + λr for the scored targets. The three scales are shown as slopes. Anchor and scored targets do not overlap. h, Double-OOD measurement allocation. S adds no measurements. T, C and TC each add 4,096 perturbed cells at 32 cells per target–context measurement; controls are unchanged. T adds 128 reference measurements of scored targets in source contexts, shared by the two query contexts. C adds 64 anchor targets in each query context. TC adds 64 reference measurements and 32 anchor targets in each query context. Orange marks new measurements in f–h; positions in the grids are illustrative. All added measurements are retrospective: existing cells that had been withheld were revealed, and no new experiments were performed.

## Results

### Learned models do not consistently outperform a scaled donor mean across study families for unseen context

When a new perturbation screen begins, historical screens may be available before any perturbation responses have been measured in the new study. We tested how access to same-study measurements affected prediction by replacing one of four out-of-family donors with a donor from the query’s study family, while holding the scoring targets, gene mask, scaling coefficient and donor count fixed. This replacement increased Skill by 0.0223 for HCT116 (95% CI, 0.0187–0.0259) and 0.0597 for HEK293T (95% CI, 0.0552–0.0646), both from X-Atlas. For Jurkat, the change in Skill was −0.0015 (95% CI, −0.0027 to −0.0003). We therefore held out entire study families to evaluate zero-shot transfer when same-study perturbation measurements were unavailable (Extended Data Table 1).

We evaluated three leave-one-study-family-out folds of Core-6, holding out Nadig (HepG2 and Jurkat), Replogle (K562 and RPE1) and X-Atlas (HCT116 and HEK293T) in turn. The benchmark comprised 2,224 targets and 6,394 genes, with the directly perturbed gene masked for each target. The reference prediction, Scaled donor mean (*s*^∗^*D*), multiplied the equal-weight mean of measured same-target responses from four out-of-family donor contexts, unscaled donor mean (*DM*), by a nonnegative scalar. We fitted this scalar in closed form to maximize mean Skill across source-side pseudo-queries. In the Context-OOD analyses, Skill was calculated as 1 − *SSE*/*SSE*_Zero_, where Zero predicts no perturbation response. We also report centered Pearson correlation (centered PCC) for response-pattern agreement and raw and centered perturbation discrimination scores (PDS) for target discrimination.

Learned models did not consistently outperform *s*^∗^*D* across held-out families (Table 1). Donor-feature ridge regression (M5a) achieved a higher family-macro Skill than *s*^∗^*D* (0.095 versus 0.066). M5a scored 0.145 on Nadig and 0.166 on Replogle, but −0.025 on X-Atlas. The other learned models shown in Table 1 also had negative Skill on X-Atlas. The scaled donor mean achieved positive family-level Skill in all three folds, including 0.041 on X-Atlas. With the source-fitted scale of 0.4283 in that fold, frozen before scoring the held-out responses, its query-level Skill was 0.097 for HCT116 and −0.030 for HEK293T.

**Table 1.**
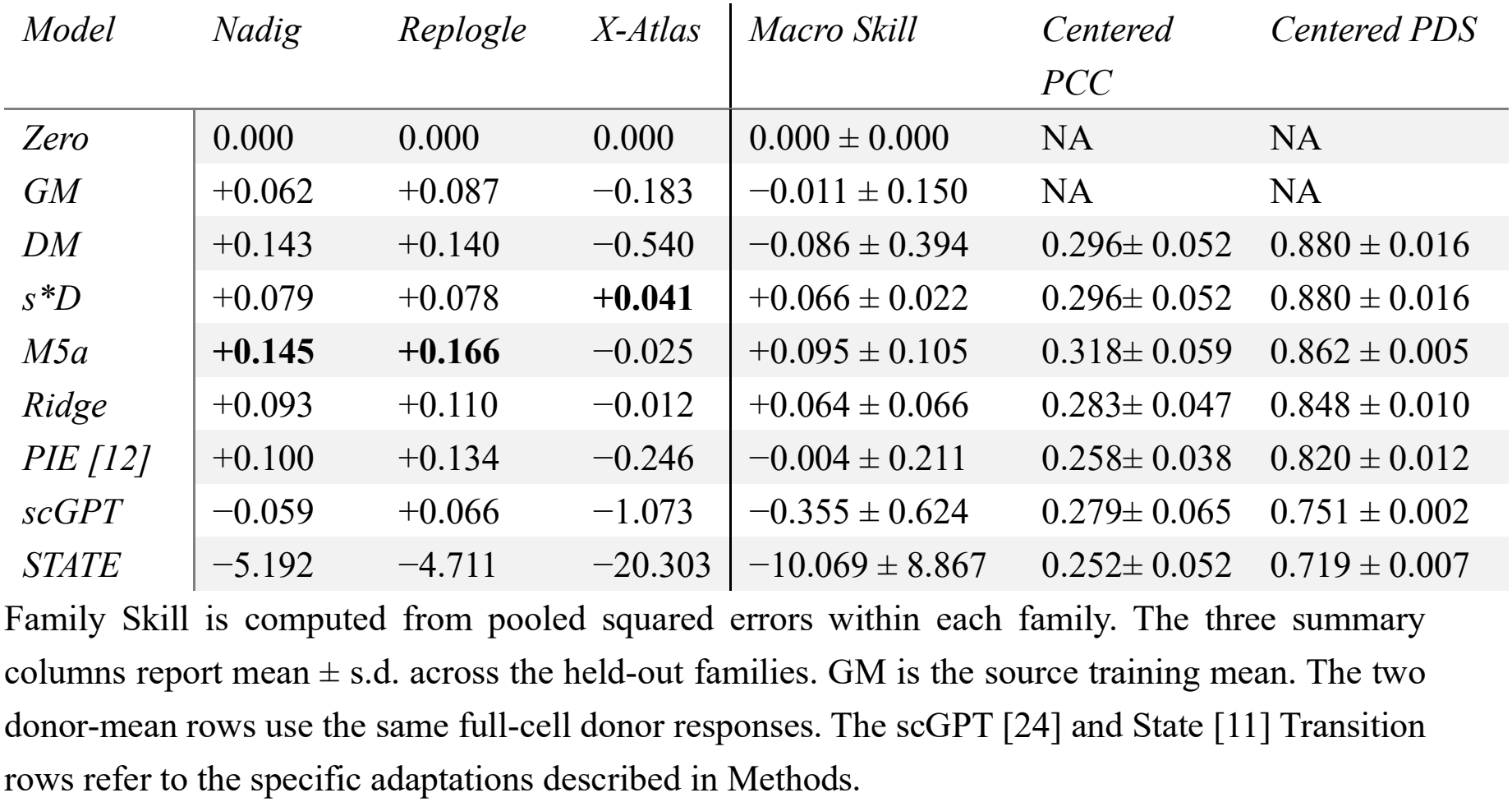
Zero-shot Context-OOD prediction under leave-one-study-family-out evaluation (mean ± SD)

The comparison with M5a was sensitive to the donor scale. Unscaled *D*M achieved Skill of 0.143 on Nadig and 0.140 on Replogle, narrowing the gap to M5a in both families, but scored −0.540 on X-Atlas. Positive global rescaling preserved the centered PCC and PDS of *D*M within each fold. M5a had higher centered PCC in all three families (family mean, 0.318 versus 0.296), while *s*^∗^*D* and unscaled *D*M had the highest centered PDS among the methods shown in Table 1 (family mean, 0.880 versus 0.862 for M5a). In a separate diagnostic, we rescored five models after subtracting each model’s mean prediction across targets to assess the effect of shared predictions on Skill and PDS (Extended Data Fig. 1). Model ordering depended on whether the metric measured squared error, response-pattern agreement or target discrimination.

We also compared *s*^∗^*D* and M5a using disjoint halves of the perturbation and control cells. We estimated gene weights and responsiveness on half A and scored the frozen predictions on half B. Across all evaluable X-Atlas targets, M5a scored below *s*^∗^*D* under *t*^2^ weighting (M5a minus *s*^∗^*D*, −0.012, 95% CI, −0.015 to −0.009). The difference had the same direction under absolute-*t* weighting and unweighted scoring. On the responsive X-Atlas subset defined using half A, M5a scored higher under both weighting schemes, while the unweighted difference had an interval that included zero (Extended Data Table 2). Thus, the relative performance of the two predictors depended on the held-out family and the targets used for scoring.

### Oracle rescaling reduces transfer error, but control-based corrections does not transfer consistently

Using single-cell reserves, we estimated that cell-sampling noise accounted for approximately 64% of the measured response energy on the primary X-Atlas [23] scoring subset. The estimated Skill ceilings were 0.385 for HCT116 and 0.341 for HEK293T (mean, 0.363, 95% CI, 0.346–0.380, Fig. 2a). On this subset, the mean of the two query-specific Skill-to-ceiling ratios for *s*^∗^*D* was 9.2%, with individual ratios of approximately 26% for HCT116 and −7% for HEK293T.

**Fig. 2.**
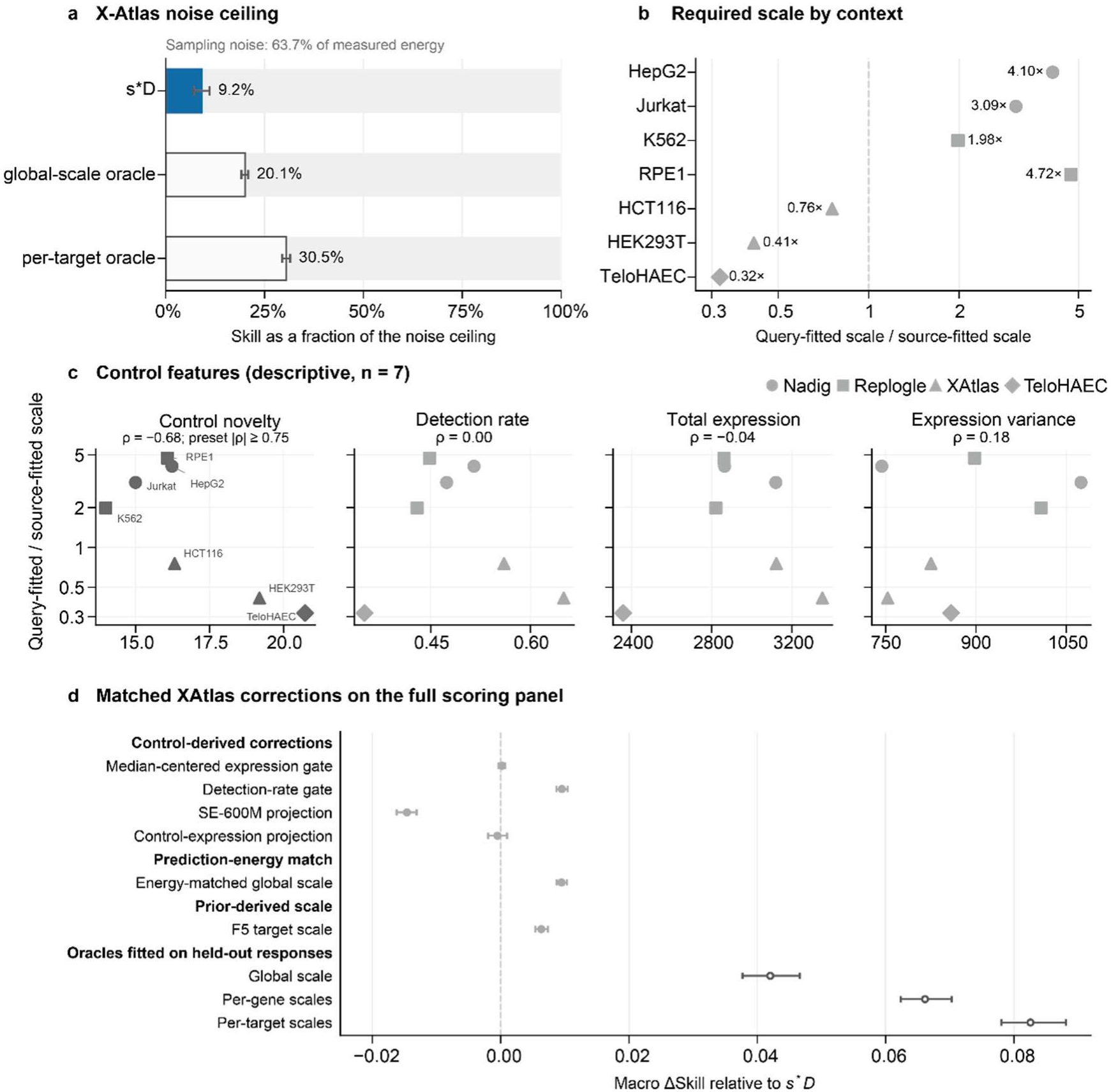
Noise ceiling, response scale and control-based corrections in Context-OOD. a, Skill as a fraction of the estimated noise ceiling, averaged over the two X-Atlas queries (1,723 HCT116 and 1,715 HEK293T targets). s*D is the donor mean multiplied by a scale fitted without query responses. Oracles use one scale per query or one per target. b, Scale fitted to query responses divided by the source-fitted scale. Symbols mark the study. Dashed line, equal scales; log axis. c, The ratio in b plotted against four summaries of unperturbed control cells. Control novelty is the distance between query and donor control profiles. ρ, Spearman correlation; |ρ| ≥ 0.75 was one of three preset screening criteria. The comparison is descriptive; no significance test was done. d, Change in Skill relative to s*D, averaged over the two X-Atlas queries on all 2,224 targets. The energy-matched scale is one multiplier chosen to match the squared norm of the detection-rate-gated prediction. F5 is a prior-based model. Open bars (a) and open circles (d) are oracles, fitted and scored on the same held-out responses, so their values are optimistic. Error bars in a and d are 95% bootstrap intervals over targets (paired in d).

We next fitted oracle corrections to the held-out responses (Fig. 2d). Each oracle was fitted and scored on the same response estimates, so these are optimistic in-sample benchmarks for the fitted rescaling rules. On the full 2,224-target X-Atlas panel, one global scale per query increased mean Skill by 0.042 over *s*^∗^*D*. Separate scales for each gene or each target increased Skill by 0.066 and 0.083, respectively. A single scale per query thus recovered approximately half the Skill gain achieved by per-target rescaling. On the primary scoring subset used to estimate the noise ceiling, the global and per-target oracles reached 20% and 31% of that ceiling, respectively. Across the four held-out Nadig and Replogle queries, the single-scale oracle increased mean Skill by 0.077 over the source-fitted baseline.

We then tested whether unperturbed query controls could estimate these corrections without local perturbation measurements. On X-Atlas, gene-wise control-expression gating reduced Skill by 0.0045. Median-centering the gate brought its difference from *s*^∗^*D* to +0.0002. Target-gene control scaling and projections based on State Embedding (SE-600M) or control expression also yielded no gain (Fig. 2d and Extended Data Table 3). A median-centered detection-rate correction improved Skill by 0.0095 (95% CI, 0.0087–0.0104). Its advantage over an energy-matched global rescaling was 0.00004 (95% CI, −0.00035 to 0.00045), providing little evidence of additional benefit from gene-wise modulation.

Across seven contexts, the oracle scale ranged from 0.32 to 4.7 times the source-fitted scale. It was higher than the source-fitted value in Nadig [25] and Replogle [6] and lower in X-Atlas and TeloHAEC [26] (Fig. 2 b,c). The basic control statistics examined showed associations with this ratio (Spearman *ρ*, −0.04 to +0.32). Across the seven contexts, the distance between query and donor controls showed the strongest association with the required scale adjustment (Spearman ρ = −0.68). In a separate evaluation across 23 contexts and nine study-family holdouts, none of the tested control-derived regressions met the prespecified improvement threshold of 0.005 Skill. Regressions using Stack embeddings [27], SE-600M (STATE) [11] embeddings or technical metadata produced slightly negative Skill differences. Regression on control means yielded +0.0040 (Extended Data Table 4).

We also tested whether covariance structure in unperturbed query cells could improve the predicted response profile. The top ten principal components estimated from 512 query control cells captured 38–62% of perturbation signal energy across the evaluated contexts. On the four held-out Nadig and Replogle queries, rescaling the donor prediction separately within and outside this subspace improved Skill by 0.029 and increased differentially expressed gene (DEG) sign agreement, while reducing centered PDS by 0.061 and raw PDS by 0.082. The tested subspace correction reduced Skill by 0.016 in the retrospective TeloHAEC evaluation. Gains from the tested control-based corrections thus varied across queries and metrics.

### Distributing a fixed cell budget across donor contexts improves transfer

We tested whether a fixed number of perturbed cells was better sampled across donor contexts or within a single context. Within each Core-6 fold, we averaged responses with equal weights in each donor subset and held the source-fitted scale fixed across subsets and sampling depths. The strict equal-budget comparison included targets with at least 32 cells in each of the four eligible donor contexts (Cohort A, with 1,624, 1,345 and 1,332 targets in the Nadig, Replogle and X-Atlas folds, respectively). Distributing 32 cells across four contexts (4 × 8) improved Skill by 0.0474 (95% CI, 0.0452–0.0496) and raw PDS by 0.0258 (95% CI, 0.0233–0.0285) relative to sampling 32 cells from one context (Fig. 3a). Both metrics improved in all three held-out families. The Skill gain was largest in X-Atlas (+0.120 versus approximately +0.011 in each of Nadig and Replogle). Centered PDS increased by 0.0462 overall (95% CI, 0.0435–0.0489), with family-level gains ranging from 0.0335 to 0.0532. Mean Skill was still below zero at this budget for both 4 × 8 (−0.066) and 1 × 32 (−0.113). In a sensitivity analysis across all 2,224 targets, with sampling capped by the available cells for each donor and target (Cohort B), the gains were 0.0607 in Skill and 0.0241 in raw PDS (Extended Data Table 5).

**Fig. 3.**
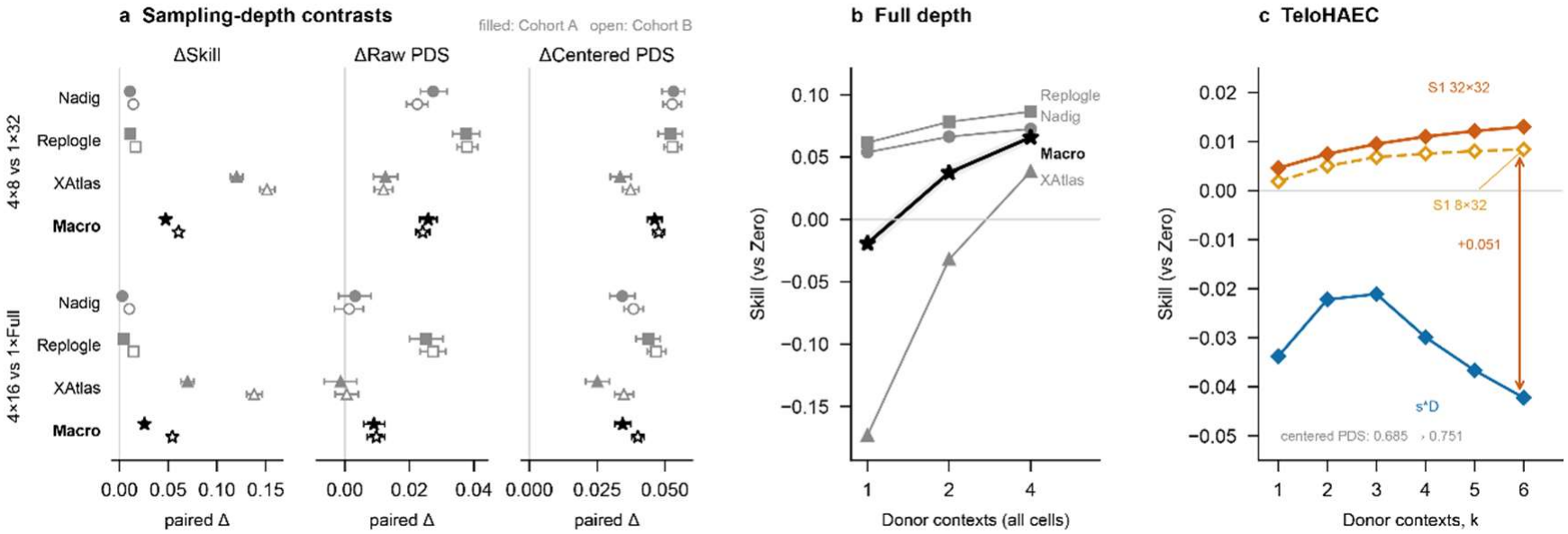
Donor breadth and prediction performance in Context-OOD. a, Paired differences between donor designs (donor contexts × cells per target in each). Positive values favor four donor contexts. Top, 4 × 8 minus 1 × 32. Bottom, 4 × 16 minus all available cells from one donor context (1 × Full); these totals are not matched. Cohort A includes targets with at least 32 cells in all four donor contexts (1,624, 1,345 and 1,332 targets in the Nadig, Replogle and X-Atlas folds). Cohort B includes all 2,224 targets, with sampling capped by the cells available. Error bars, 95% paired bootstrap intervals over targets. b, Skill with all available cells from one, two or four donor contexts in Cohort A. The shaded band is the 95% bootstrap interval for the macro-average. In a and b, the source-fitted scale is fixed within each fold. c, Skill on TeloHAEC (320 scored targets), averaged over all donor subsets of size k. The scale in s*D is refitted on source data for each subset. S₁ rescales the same prediction using 8 or 32 local anchors with 32 cells each. Arrow, S₁ (8 × 32) minus s*D at k = 6. Centered PDS (shown from k = 1 to 6) is the same for all three curves. This analysis is retrospective and descriptive.

At full depth, mean Skill in Cohort A increased from −0.019 with one donor to 0.038 with two and 0.066 with four. Centered PCC rose from 0.191 to 0.250 and 0.310 over the same steps (Fig. 3b). Among two-donor subsets, pairs drawn from different studies had slightly lower Skill than pairs drawn from the same study (−0.0048, 95% CI, −0.0053 to −0.0043), but higher centered PCC (+0.0058, 95% CI, 0.0048–0.0068) and raw PDS (+0.0043, 95% CI, 0.0025–0.0062). In separate analyses, inverse-variance weighting offered little improvement over equal weighting, while weighting donors by DepMap [28] dependency or expression similarity reduced oracle-scaled Skill (Extended Data Fig. 2).

In a retrospective TeloHAEC evaluation, we examined all 63 non-empty subsets of the six Core-6 donors. Mean raw and centered PDS increased with donor count. With the scale fixed at its six-donor value, mean Skill increased by 0.022 from four to six donors. When the scale was refitted on the source data for each subset, mean Skill peaked at three donors (−0.021) and declined by 0.012 from four to six donors (95% CI, −0.016 to −0.009). Mean Skill remained below zero at every donor count under both scaling rules, although five individual subsets achieved positive Skill after subset-specific refitting. The six-donor source-fitted scale was 0.40, compared with a query-fitted oracle scale of 0.13. Thus, adding donors improved target discrimination on TeloHAEC, while source-side scale refitting reversed the Skill gain from four to six donors.

### Small local anchor panels improve cross-context prediction by rescaling donor responses

We next tested whether a small panel of perturbations measured in the query context could estimate the scale of a donor prediction. We projected these local anchor responses onto the corresponding donor responses in *D* and shrank the resulting scale estimate toward *s*^∗^. The shrinkage weight was selected using source-side pseudo-queries. The resulting prediction, S1, rescaled *D* and was evaluated on targets outside the anchor panel (Fig. 4).

**Fig. 4.**
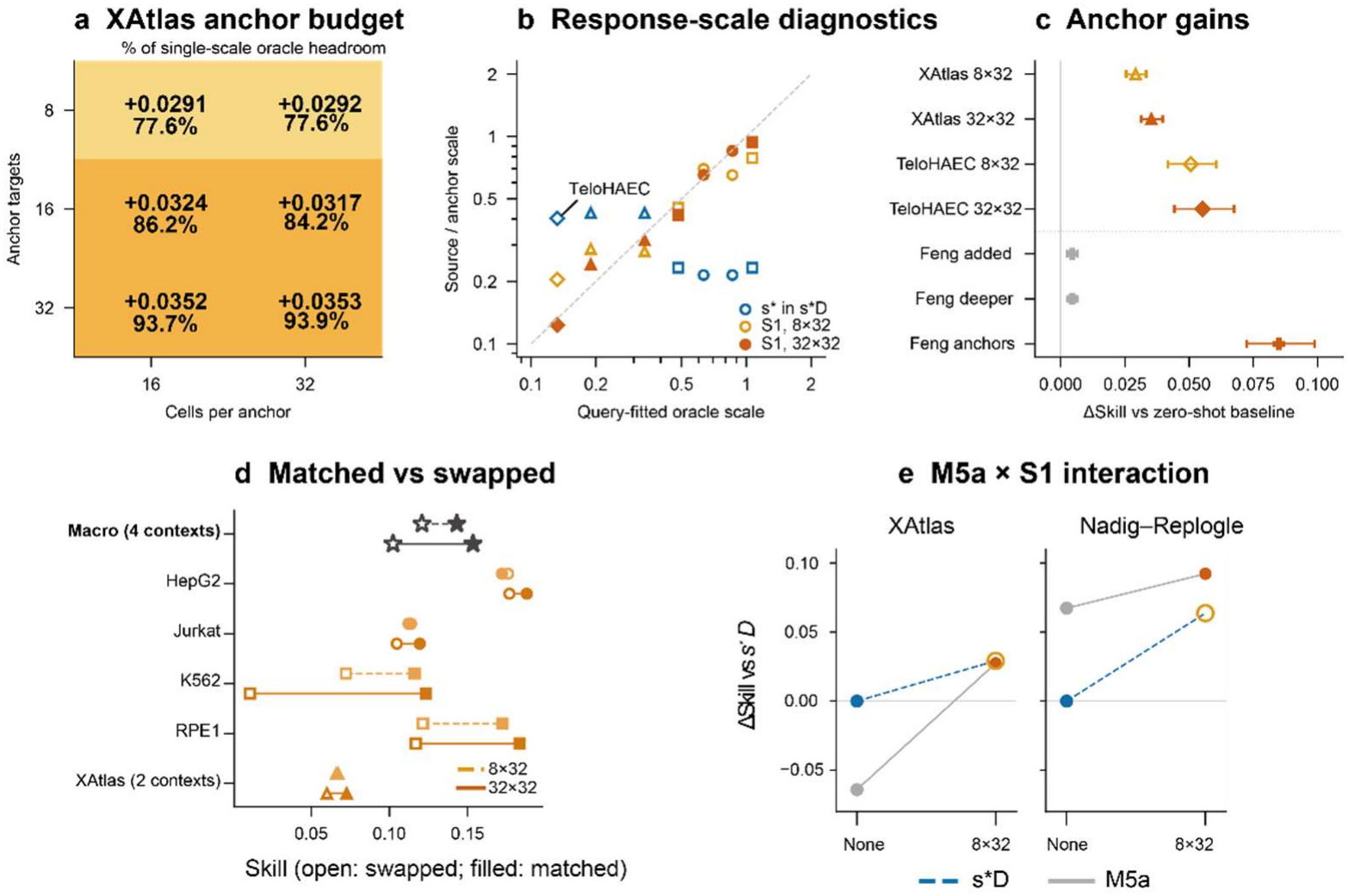
Local anchors correct response scale in Context-OOD. Anchors are targets measured in the query context and excluded from scoring. S₁ uses them to rescale the donor mean. Panel sizes are anchor targets × cells per anchor. s*D is the donor mean with a source-fitted scale. a, Skill gain of S₁ over s*D, averaged over the two X-Atlas queries. Percentages are the share of the gain obtained by an oracle that fits one scale per query to the scored responses. b, Source-fitted scale (s*) and mean S₁ scale against the query-fitted oracle scale. Dashed line, equal scales; log axes. c, Skill gain over a baseline without local anchors. X-Atlas and TeloHAEC show S₁ minus s*D. Feng compares three uses of 768 extra perturbed cells: a seventh donor (TeloHAEC), more K562 donor cells for the same 32 targets, or four anchors × 32 cells in each of six query contexts. The Feng baseline is a scaled six-donor mean, and all 248 scored targets are included. TeloHAEC and Feng are retrospective. d, Skill of S₁ with the scale from the query’s own anchors (filled) or from the other context in the same study (open). Macro, mean of the four Nadig and Replogle contexts. e, Skill change relative to unanchored s*D, before and after rescaling s*D or M5a with 8 × 32 anchors. M5a is a learned model. Lines connect point estimates. Symbols in b–d: circle, Nadig; square, Replogle; triangle, X-Atlas; diamond, TeloHAEC; plus, Feng; star, macro.

In the X-Atlas holdout, eight randomly selected anchors with 32 cells each increased mean Skill by 0.0292 over *s*^∗^*D* (95% CI, 0.0255–0.0333), recovering 77.6% of the gain obtained by fitting a single oracle scale to the same scored targets (Fig. 4 a,b). Skill increased by 0.0553 for HEK293T (95% CI, 0.0503–0.0605) and by 0.0031 for HCT116 (95% CI, −0.0013 to 0.0077). With 32 anchors at the same depth, the gain rose to 0.0353, recovering 93.9% of the single-scale oracle gain on this scoring panel. At eight anchors, reducing depth to 16 cells per anchor yielded a similar gain (+0.0291). In all three matched-cell comparisons in both X-Atlas and TeloHAEC, sampling more anchors at 16 cells each yielded higher Skill than sampling fewer at 32 cells each.

In the retrospective TeloHAEC evaluation using all six Core-6 donors, S1 increased Skill by 0.051 at 8 × 32 (95% CI, 0.042–0.061) and 0.055 at 32 × 32 (Fig. 4c). The scale fell from 0.40 to 0.20 and 0.12 at the two budgets, respectively, compared with a query-fitted oracle scale of 0.13. After local rescaling, mean Skill was positive at every donor count and changed little beyond four donors (Fig. 3c). In a matched comparison in which each model received the same 8 × 32 anchors for global rescaling, S1 had the highest Skill (S1, +0.008, M5a, +0.002, Ridge, −0.031, and PIE, −0.053). S1 also had the lowest weighted mean squared error under both split-half DEG weighting schemes, with only a small difference from anchor-rescaled M5a (Extended Data Table 6). At the same 8 × 32 budget, adding target-level reliability weighting to S1 improved Skill by 0.0059 in X-Atlas but changed it by −0.0050 in TeloHAEC (Extended Data Fig. 3).

The value of matching the scale to the exact query context varied across studies (Fig. 4d). Across the four Nadig and Replogle queries, using the scale estimated from the query’s own anchors improved mean Skill by 0.022 at 8 × 32 and 0.051 at 32 × 32 relative to using the scale estimated in the other context from the same family. At 8 × 32, the gain was concentrated in Replogle. At that budget, exchanging scales within X-Atlas and Feng [29] retained 103.7% and 96.5% of the mean Skill gain from local rescaling, respectively.

We then compared three uses of 768 additional perturbed cells across the six Feng contexts. From a common baseline of −0.070 Skill, profiling four local anchors at 32 cells each per context increased mean Skill by 0.085 (95% CI, 0.073–0.099). Adding a seventh donor or deepening an existing donor increased mean Skill by 0.0044 and 0.0045, respectively. Both donor strategies added measurements for the same 32 of 248 scored targets. On those 32 targets, their gains were 0.038 and 0.039, respectively. The scale estimated from local anchors was applied to all 248 scored targets. Local rescaling left raw and centered PDS unchanged, while the mean target-wise Pearson correlation after subtracting the observed mean response decreased from 0.102 to 0.076. With six donors already available, local anchors gave the largest Skill gain across the full scoring panel at this budget.

### Local anchors reduce prediction error when both context and target are unseen

Starting from Double-OOD, we compared three allocations of 4,096 additional perturbed cells, with existing control pools held fixed (Fig. 5). We crossed three study-family holdouts with five global target folds and evaluated five random seeds per fold. The reference-only allocation (T) profiled 128 target-by-context combinations in reference contexts at 32 cells each, providing same-target reference measurements for a subset of the scored targets. The local allocation (C) profiled 64 anchors at 32 cells each in each of the two query contexts. The anchors had existing reference-bank measurements and were disjoint from the scored targets. Within each query context, we used the anchors to estimate a gene-wise offset shared across scored targets and a nonnegative global scale for predictions from the source-trained Full Fusion model (F5). The split allocation (TC) combined 64 reference measurements with 32 local anchors per query context. We evaluated all three allocations and the no-additional-measurement baseline (S) on a common scoring panel, including targets for which T provided no new measurements. Skill in this analysis was computed relative to the control-weighted training mean.

**Fig. 5.**
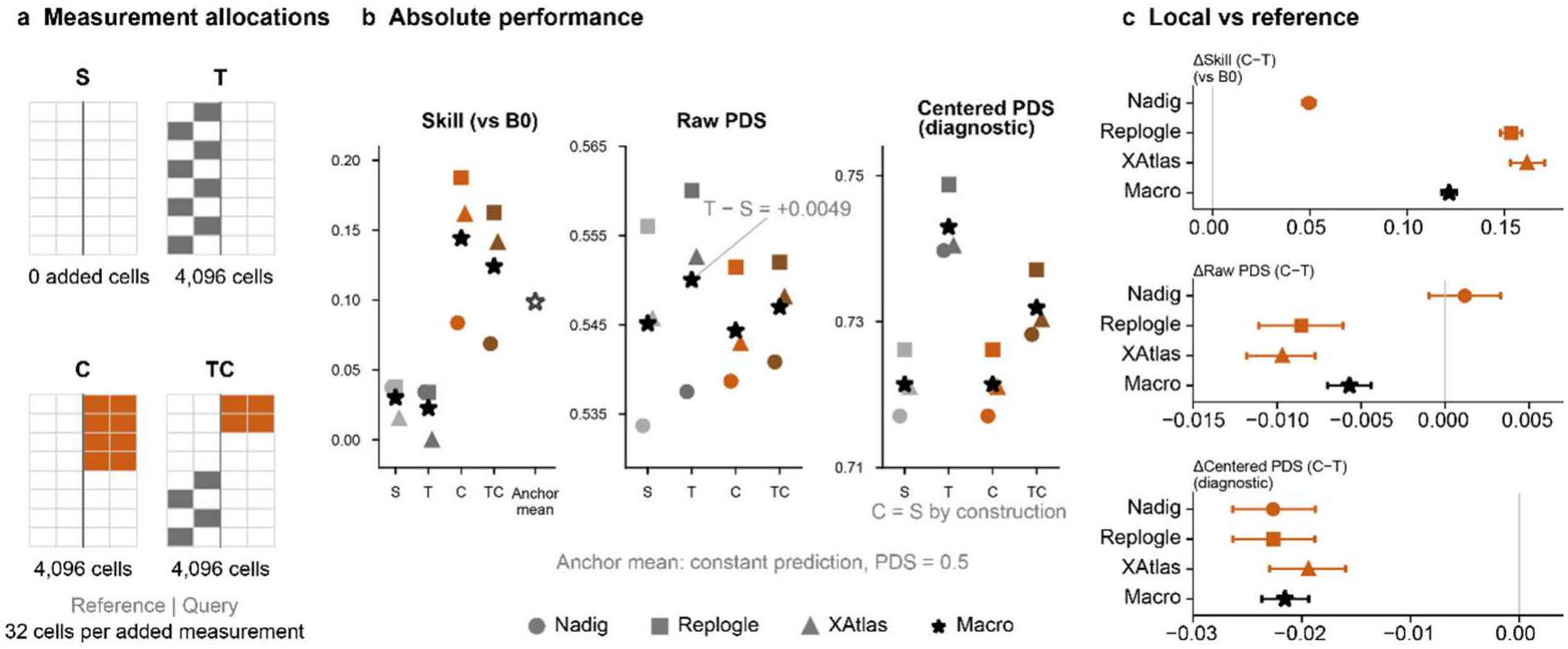
Spending a fixed measurement budget in Double-OOD. a, Four ways to allocate measurements (rows, targets; columns, contexts; schematic). S adds no cells and uses the F5 model trained on source data. T, C and TC each add 4,096 perturbed cells, at 32 cells per target in one context; controls are unchanged. T adds 128 measurements of some scored targets in reference contexts (gray). C adds 64 anchor targets in each of the two query contexts (orange). TC adds 64 reference measurements and 32 anchors per query context. Anchors are never scored. b, Performance on the same scored targets. C and TC use anchors to correct the F5 prediction. Anchor mean gives every target in a query context the same predicted response, estimated from the anchors used in C. C and S have equal centered PDS because the C correction does not change target rankings after centering. c, C minus T. Positive values favor local anchors (C); negative values favor reference measurements (T). Error bars, 95% paired bootstrap intervals over targets (2,000 draws). Results cover 15 folds (three study families × five target partitions) and five random seeds. Macro is the mean of the three families. Skill is measured against B0, the control-weighted source training mean. Higher is better for all metrics. All added measurements come from existing data that had been withheld.

C exceeded T by 0.122 Skill (95% CI, 0.118–0.125), with positive differences in all three held-out families (+0.050 in Nadig, +0.154 in Replogle and +0.162 in X-Atlas). Relative to S, C increased Skill by 0.114 (95% CI, 0.110–0.118), while T changed it by −0.0075 (95% CI, −0.0084 to −0.0066). TC exceeded T by 0.102 (95% CI, 0.098–0.105), and C exceeded TC by 0.020 (95% CI, 0.019–0.021). T exceeded both S and C by 0.022 in centered PDS (95% CI, 0.019–0.024), with C and S having identical centered PDS. T also exceeded C by 0.0057 in raw PDS (95% CI, 0.0044–0.0070). Raw PDS ranged from 0.544 to 0.550 across the three allocations.

An equal-budget anchor-mean baseline estimated one response vector per query context from the same local anchors and applied it to every scored target. It achieved 0.099 Skill, exceeding T despite having raw and centered PDS of 0.5. The anchor-adjusted F5 predictions improved Skill by a further 0.046 and centered PDS by 0.221 over the anchor-mean baseline. Increasing sampling depth from 32 cells per measurement to the full available counts added 0.006 Skill for T, 0.006 for C and 0.011 for TC, with raw PDS difference intervals spanning zero. At the tested budget, local anchors gave the largest reduction in squared prediction error across the common scoring panel, while reference-target profiling gave the largest improvement in target discrimination.

### Prior-driven models improve Target-OOD prediction mainly for targets with reproducible responses

We evaluated prior-driven prediction for globally held-out targets in four cellular contexts where measurements of other targets were available (Target-OOD, Fig. 6). The development benchmark included 9,428 target-by-context queries spanning 2,388 targets and 6,550 genes. In each of five folds, the evaluation targets were held out across all contexts. Skill in this analysis was computed relative to the outer-fold global training mean. The five-seed Full Fusion ensemble (F5r), which used 29 biological prior channels and the query context’s unperturbed control profile [18], achieved a macro-average Skill of 0.268. On the same evaluation panel, the five-seed PIE ensemble scored 0.231. Ridge regression and prior-based nearest-neighbor retrieval (Prior-kNN), which used the same 29 prior channels as F5r, scored 0.204 and 0.195, respectively. The within-context training mean scored 0.078, and matched random retrieval scored 0.052. Zero scored −0.139 on this scale, giving an F5r–Zero difference of 0.407 (95% CI, 0.394–0.418, Fig. 6a).

**Fig. 6.**
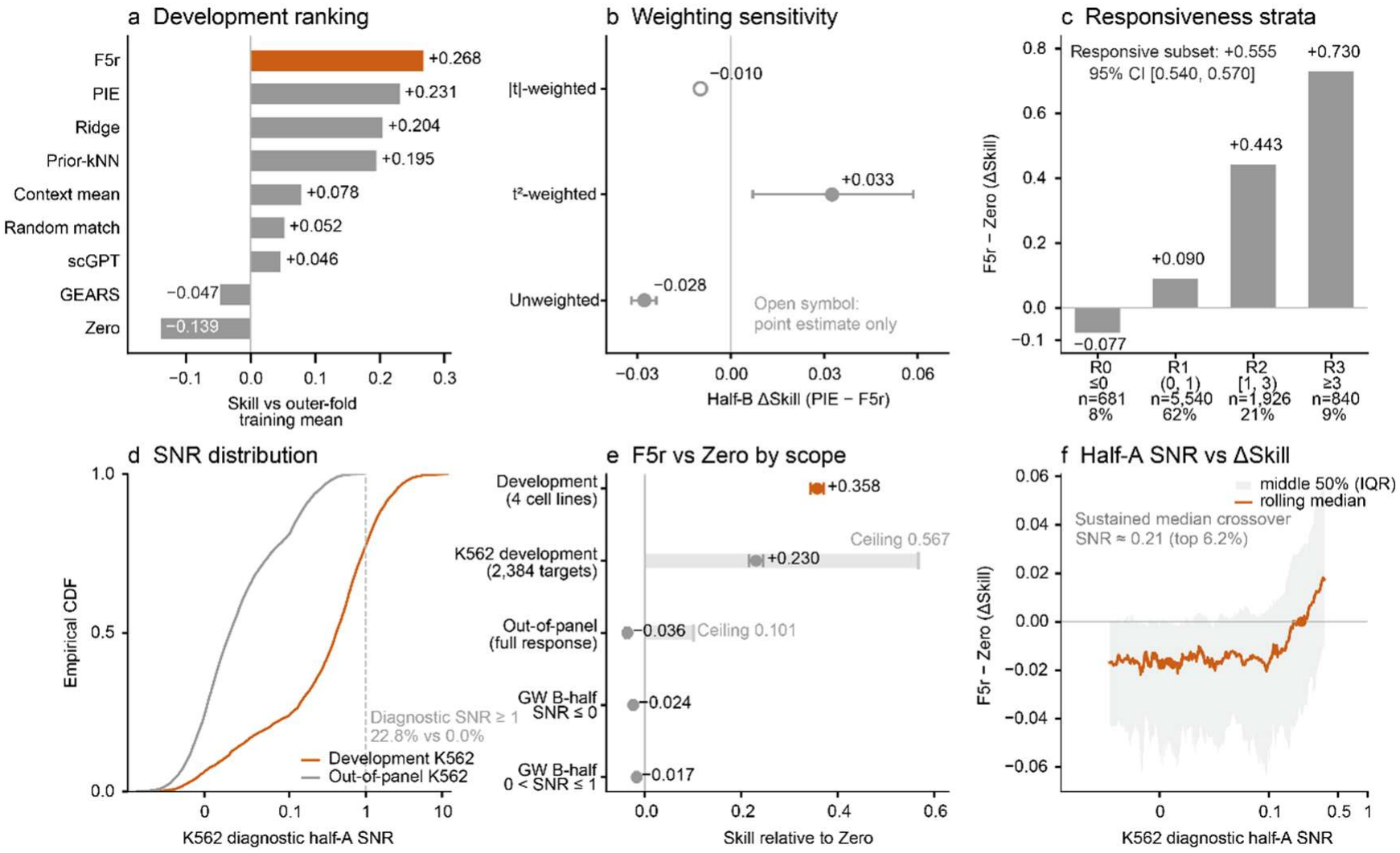
Target-OOD performance depends on response signal. a, Skill on the development benchmark: 9,428 target–context pairs (2,388 targets, four Nadig and Replogle contexts, five target folds). Skill is relative to the mean response of the training targets in each fold and is averaged over the two families. F5r and PIE are averages of five trained models. b, PIE minus F5r under three gene weightings. Positive values favor PIE. Gene weights come from half of the cells (half A), and scores come from the other half (half B), on 8,987 pairs with at least 20 perturbed cells. The |t|-weighted point has no interval. c, F5r minus Zero, scored on half B and grouped by the signal-to-noise ratio (SNR) in half A. Skill reference as in a. Labels give the SNR range, number of pairs and share of pairs. The responsive subset is R2 and R3 (SNR ≥ 1). d, Cumulative distribution of half-A SNR for 2,388 development and 7,323 out-of-panel K562 targets from the same screen. The SNR in d–f leaves out control-cell noise, which is included in c. Dashed line, SNR = 1. e, F5r Skill with Zero as the reference. Ceiling, estimated noise ceiling for the same targets. Top three rows use all cells. Bottom two rows use half-B scores for out-of-panel targets (GW, genome-wide), grouped by half-A SNR (1,750 and 5,573 targets). f, Error reduction by F5r relative to Zero on half B, per out-of-panel target. Line and band, median and interquartile range in sliding windows of 250 targets. Dot, the SNR above which the median stays positive; 6.2% of targets lie at or above it. Zero predicts no response. Error bars, 95% bootstrap intervals over targets. The symmetric log axes in d and f are linear near zero. Out-of-panel K562 targets are new targets, not an independent study.

We used one half of the perturbed cells to estimate response signal-to-noise ratio (SNR) and the other half to score the frozen predictions. On the scoring half, F5r exceeded Zero by 0.306 Skill across all evaluable queries and by 0.555 on the prespecified responsive subset (SNR ≥ 1, 95% CI, 0.540–0.570), which comprised 1,095 Nadig and 1,671 Replogle queries. The gain over Zero increased from −0.077 in the lowest-signal stratum (R0) to +0.090 in R1, +0.443 in R2 and +0.730 in R3. The two lowest strata accounted for 69% of evaluable queries (Fig. 6c). On the responsive subset, Prior-kNN and Ridge exceeded Zero by 0.526 and 0.507 Skill, respectively. Under split-half DEG weighting, the relative ranking of F5r and PIE depended on the weighting scheme (Extended Data Table 7).

On 7,323 targets outside the development panel from the same Replogle K562 genome-wide screen, F5r had 3.6% higher squared error than zero prediction (Fig. 6 d,e). The estimated reproducible signal share was 0.10 in the out-of-panel targets and 0.56 in the development K562 data. None of the out-of-panel targets met the prespecified responsiveness threshold of SNR_A_ ≥ 1 . This evaluation assessed generalization to held-out targets within the same screen. Whether the gains observed for responsive targets extend to other targets remains open.

## Discussion

A source-scaled donor mean was a strong zero-shot baseline for predicting perturbation responses in held-out study families. Learned models improved on it in some families and scoring subsets, but their rankings depended on the metric: M5a had the highest macro Skill, whereas the scaled donor mean was the only model with positive Skill on X-Atlas and had the highest centered PDS in every family. Recent out-of-distribution benchmarks and studies of perturbation transportability have examined how prediction changes when the biological context shifts [30, 31]; our study-family holdouts extend this comparison to independently generated screens. In X-Atlas, cell-sampling noise accounted for about 64% of the measured response energy, and an oracle that fitted a single scale per query context to the held-out responses reduced prediction error. The required scale varied across contexts, and the control-based corrections we tested gave inconsistent gains. Even per-target oracle rescaling reached only 31% of the estimated noise ceiling on the primary X-Atlas scoring subset. Beyond sampling noise, transfer error therefore included a context-wide shift in response magnitude that a single parameter could largely correct, but most of it lay in gene-level response shape that rescaling could not recover. A decomposition of responses across four cell lines similarly separated a shared template from context-specific interactions that zero-shot models failed to recover [16]; our results extend this to independent study families and platforms and show that the shared magnitude component can be calibrated with one parameter. Related studies likewise report that models recover broad response patterns while missing finer context-specific differences, including genetic effects that depend on the stimulus [32, 33].

The value of additional measurements depended on what the reference bank already contained. In Core-6, distributing a fixed number of perturbed cells across donor contexts improved both Skill and target discrimination relative to sampling one donor more deeply. In TeloHAEC, adding donors continued to improve target discrimination, but with a source-fitted scale Skill declined from four to six donors, because TeloHAEC required a much smaller scale than the source contexts; an anchor-estimated scale restored a monotonic, though rapidly saturating, gain. In X-Atlas, eight local anchors profiled at 32 cells each recovered 78% of the gain over the donor mean available from an oracle single scale, and in the retrospective Feng comparison, with six donors already available, local anchors improved Skill across the full scoring panel more than adding or deepening a donor at the same incremental cell budget. Whether anchors had to come from the exact query context depended on the study: own-context anchors outperformed exchanged anchors in the Nadig and Replogle contexts, whereas the two X-Atlas contexts shared a common downward correction. Previous studies have shown that measuring a subset of perturbations in the recipient context improves cross-context transfer, through same-target anchors [22] or centered transfer on the 2025 Virtual Cell Challenge benchmark [34]. Our budget comparisons quantify how such local measurements compare with adding or deepening reference contexts when the number of additional cells is fixed. When the query study family and the evaluation targets were both held out, local anchors reduced squared prediction error more than profiling the evaluation targets in reference contexts at the same incremental cell budget, whereas reference-target profiling gave slightly better target discrimination. Local anchors estimate the shared baseline and scale of the query context, whereas a same-target measurement, even from another context, carries information about target identity, consistent with reports that same-target reference measurements preserve the distinctions among interventions that models otherwise compress [22]. The better allocation therefore depends on whether the goal is accurate response estimates or discrimination among targets. In Target-OOD, measurements of other perturbations were available in the query context, while the evaluation targets were held out across all contexts. In that development benchmark, the gain of F5r over zero prediction increased with split-half signal-to-noise and was negative in the least reproducible stratum, which was negative in the least reproducible stratum (8% of queries). On out-of-panel targets from the same K562 genome-wide screen, F5r did not outperform zero prediction, but these targets carried little reproducible signal and none met the prespecified responsiveness threshold. Prior-driven prediction is therefore informative mainly for targets with measurable responses, and evaluations dominated by unresponsive targets cannot distinguish a useful model from zero prediction [17].

These distinctions matter for benchmarking. Squared prediction error, response-pattern agreement and target discrimination should be reported separately, consistent with frameworks that evaluate distinct components of perturbation prediction [35], and the reference prediction used to calculate Skill should be stated explicitly, because the choice of reference determines what a positive score represents. When disjoint cell subsets are available, response-noise estimates for the scoring panel and responsiveness strata defined independently of scoring help interpret model comparisons, as in noise-aware frameworks that relate predictive performance to recoverable signal and empirical bounds [36]. We propose the source-scaled donor mean and its anchor-rescaled counterpart as minimal baselines for zero-shot and local-anchor evaluations, respectively, and zero prediction as a required baseline when evaluation targets may lack reproducible responses.

This study has several limitations. Core-6 included only three study families and also informed method development, so its results may be optimistic relative to new study families. The TeloHAEC and Feng evaluations were retrospective, and the Double-OOD budget comparison evaluated alternative allocations by withholding and then selectively revealing existing Core-6 measurements rather than by prospective experiments. Weighted scoring was evaluated only for selected contrasts, and some model rankings depended on the weighting. In the matched TeloHAEC comparison, each learned model received the same local anchors only for global rescaling; fine-tuning the models on those anchors remains to be tested. Our pseudobulk endpoints summarize average transcriptional responses and can obscure cell-state-dependent response programs and cell-to-cell variation [37, 38]. Random cell splits within a pooled screen can also share clones, so split-half agreement measures reproducibility within the sampled screen and may overestimate agreement between independent experiments; cell-level variance estimates of the noise ceiling share this assumption of independent cells. Finally, the K562 genome-wide screen contained no out-of-panel targets that met the prespecified responsiveness threshold, so it could not assess whether the high-signal advantage observed in development extends to responsive targets outside the development panel.

Prospective comparisons across new study families could establish when broader donor coverage yields diminishing returns and whether targeted anchor selection improves on random panels. In Core-6, spreading a fixed cell budget across donor contexts improved Skill and target discrimination. With an established reference bank, local anchors reduced squared error across many scored targets. Starting from Double-OOD, spending the same budget on local anchors gave lower squared error, while profiling the evaluation targets in reference contexts gave better target discrimination. Where to spend the next measurement budget therefore depends on which responses are already available and which prediction outcome matters for the intended use.

## Methods

### Datasets and perturbation responses

Core-6 comprised six Perturb-seq contexts from three study families: HepG2 and Jurkat from Nadig (GSE264667), K562 and RPE1 from Replogle (PRJNA831566 and the authors’ processed-data release), and HCT116 and HEK293T from X-Atlas/Orion. The Core-6 Context-OOD and Double-OOD analyses used a common axis of 2,224 targets and 6,394 genes. We masked each target’s own gene when scoring squared error. In the main Core-6 model comparison, perturbation discrimination was scored on a fixed panel of 4,494 genes after excluding genes corresponding to benchmark targets.

For each cell, we divided counts by the library size on the supplied count-file feature axis, multiplied by 10^4^ , and applied *log*(1 + *x*) before projecting expression onto the common gene axis. A pseudobulk response was the mean normalized expression of cells assigned to a target minus the mean normalized expression of eligible non-targeting control cells. The Core-6 cache manifests recorded source-file hashes, selected cell identifiers and raw row indices.

Retrospective Context-OOD analyses used TeloHAEC from the Schnitzler endothelial screen [26] (GSE210681) and six contexts from the Feng day-3 targeted screen (PRJEB81502) [29]. For TeloHAEC, we retained cells with exactly one author-designated good singlet guide call and matched target symbols exactly to Core-6. Full-cell responses used all 2,222 eligible negative controls. A separate sampling cache contained 512 controls and up to 32 perturbed cells per target, sampled without replacement. For Feng, we subtracted matched non-targeting control means within batch and inlet strata and averaged the stratum-level responses in proportion to the number of perturbed cells. The six contexts shared 288 targets with at least five cells per context. Of these, 281 were eligible for anchor sampling at 32 cells per target.

### Holdout design and model inputs

In Context-OOD, we held out both contexts of one Core-6 study family at a time. Each fold therefore had four eligible donor contexts with same-target perturbation measurements. In the donor-replacement diagnostic, we replaced one of four out-of-family donors with a donor from the query’s own family while holding the scoring targets, gene mask, scale and donor count fixed.

In Double-OOD, we crossed the three study-family holdouts with five globally target-disjoint partitions, yielding 15 folds. Source training in each fold excluded the query family and the test targets. Each budget arm subsequently received only its assigned additional measurements. In Target-OOD, we withheld each test target across all contexts in its outer fold. The development benchmark contained 9,428 target-by-context queries across 2,388 targets and 6,550 genes in five outer folds.

The Context-OOD donor-mean estimators used measured same-target donor responses. M5a was a ridge regression baseline that also received measured same-target donor responses. Analyses that supplied unperturbed query control expression, covariance or embeddings were evaluated as separate input conditions. In the matched TeloHAEC comparison, M5a, Ridge and PIE received the same local anchor panels as S1. Each model’s predictions were globally rescaled using its own predictions for the anchors, with model parameters held fixed.

For Target-OOD, the five-seed Full Fusion residual ensemble (F5r) used 29 biological prior channels and the query context’s unperturbed control profile. Direct Ridge and Prior-kNN used the same 29 prior channels. PIE was trained separately as a five-seed ensemble under the same outer target holdouts, using its own input representation. We mapped its 6,408 native output genes to the common axis and filled the remaining 142 coordinates with the outer-fold training mean. The within-context training-mean comparator used only eligible training targets from the query context. The matched random-donor comparator used the same candidate support, neighbor weighting and fallback as Prior-kNN.

### Source-scaled donor mean

For each target, we averaged the available same-target donor responses with equal weights to obtain *D*. The primary zero-shot model, *s*^∗^*D*, used a nonnegative scale fitted on cross-family source pseudo-queries. For pseudo-query *q*, let *Y*_q_ be the observed response, *D*_q_ the donor prediction, *M*_q_ the scoring mask and 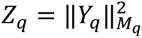. We fitted

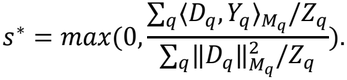

Normalizing each pseudo-query’s contribution by its zero-response squared error makes this closed-form fit maximize mean Skill relative to zero prediction across source pseudo-queries. For the X-Atlas holdout, *s*^∗^ = 0.4283. The fit used the four Nadig and Replogle donor contexts and accessed neither X-Atlas perturbation responses nor X-Atlas controls. We froze the scale and predictions before scoring this analysis. X-Atlas responses had been used in earlier development analyses.

### Oracle rescaling and control-based corrections

We fitted three oracle models to held-out responses, using one scale per query context, one scale per gene or one scale per target. Each oracle was fitted and evaluated on the same masked responses. Oracle gains were calculated over *s*^∗^*D* on the corresponding scoring panel. In the anchor experiments, S1 and the single-scale oracle were compared on the same non-anchor scoring targets. The gene-wise expression gate mapped differences between query and donor control expression to multiplicative weights. We evaluated the original contrast and a version that subtracted the median contrast across genes. Both expression gates used exponential weights clipped to the interval [0.25,4]. The original expression gate used *β* = 0.5 as the coefficient on the expression contrast. The detection-rate correction used median-centered log ratios of query to donor detection rates and the same clipping interval. Its global-scaling comparator used a single multiplier chosen to match the masked squared norm of the gated prediction. The target-gene correction used the relative control expression of the perturbed gene to scale each target’s prediction. For donor reweighting, we projected the query control representation onto the affine span of the four donor representations and used the resulting coefficients to combine donor predictions. We evaluated this procedure using State SE-600M embeddings and control-expression profiles.

Across seven contexts, we calculated Spearman correlations between control features and the log ratio of the query-fitted oracle scale to the source-fitted scale. The features included detection rate, library size, expression variance, control principal-component summaries and the distance between query and donor control profiles. In a separate evaluation of 23 contexts across nine study families, we tested amplitude regression under study-family holdout using control means, technical metadata, Stack embeddings and State SE-600M embeddings. The prespecified minimum improvement was 0.005 Skill.

For the covariance analysis, we constructed a projection *P*_q_ from the ten leading right singular vectors of 512 centered query control profiles. We decomposed the donor prediction into *P*_q_*D*_q_ and (*I* − *P*_q_)*D*_q_ and fitted separate nonnegative coefficients for these components on source pseudo-queries. The fit normalized each pseudo-query’s squared-error contribution by its zero-response error. We evaluated squared error, perturbation discrimination and differential-expression sign agreement.

We estimated the X-Atlas sampling-noise ceiling from reserves of up to 32 perturbed cells per target and 512 controls per context. For each target, we summed the estimated sampling variances of the perturbed-cell and control means over the scored genes. The ceiling was one minus the ratio of summed sampling variance to summed observed response energy on the same scoring panel. The maximum observed cache reconstruction error was approximately 3.4 × 10^−7^, and the observed sampling-error calibration ratios ranged from 0.997 to 1.004. We calculated Skill-to-ceiling ratios within query on matched scoring panels before averaging across queries.

### Donor breadth and local anchor rescaling

For the Core-6 donor-breadth analysis, we held the full-data source-fitted scale fixed within each fold across donor subsets and sampling depths. For each donor–target pair and sampling seed, we drew nested samples of 8, 16 and 32 cells without replacement. Full-depth arms used full-cell pseudobulk responses. The exact-budget cohort required at least 32 perturbed cells in each of the four eligible donors and contained 1,624, 1,345 and 1,332 targets in the Nadig, Replogle and X-Atlas folds, respectively. The main comparison allocated 32 cells per target across four donor contexts (4 × 8) or to one donor context (1 × 32). A sensitivity analysis used all 2,224 targets and capped each donor–target sample at the number of cells available. For TeloHAEC, we evaluated all 63 non-empty subsets of the six Core-6 donors, fixing the scale at its six-donor value or refitting it on source data for each subset.

For a local anchor panel *A*, S1 estimated a nonnegative projection ratio from paired local responses and same-target donor predictions,

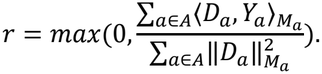

We multiplied *D* by *s* = (1 − *λ*)*s*^∗^ + *λr*. In the Feng implementation, a zero sum of squares in the anchor donor predictions returned the source scale *s*^∗^. For each budget, we selected *λ* by maximizing mean Skill over 200 source pseudo-query anchor draws on a grid from 0 to 1 in increments of 0.05. Ties favored the smaller weight. At 8 × 32, *λ* was 0.65 for X-Atlas and 0.80 for TeloHAEC. At 32 × 32, it was 0.95 for TeloHAEC.

In Core-6, smaller panels used the first targets in the same seeded orders as the larger panels. We excluded the union of the five 32-anchor panels from scoring, leaving 1,723 HCT116 and 1,715 HEK293T scoring targets. In TeloHAEC, we reserved 64 targets with at least 32 cells for anchor sampling and scored the remaining 320 targets. Equal-cell comparisons paired broader panels at 16 cells per anchor with deeper panels at 32 cells per anchor. In the within-study swap analysis, we applied a scale estimated in one context to the predictions for another context in the same study. For Feng, five disjoint eight-target panels were drawn, and all 40 reserved targets were excluded from the common 248-target scoring panel.

The separate Feng budget comparison allocated 768 additional perturbed cells across six query contexts. The local arm profiled four anchors at 32 cells each per context. The added-donor arm profiled 32 scoring targets in TeloHAEC at 24 cells per target. The increased-depth arm added 24 cells per target to the same 32 targets in K562, increasing depth from 8 to 32 cells per target. We evaluated the donor arms over both the 248-target panel and the 32 augmented targets. The local arm estimated a context-wide scale applied to all scoring targets.

### Double-OOD measurement allocation

Across 15 folds and five random seeds, we compared three allocations of 4,096 additional perturbed cells, with 32 cells per target-by-context measurement. Existing control pools were held fixed and excluded from the incremental budget. The reference-only arm (T) added 128 reference-context measurements, supplying same-target responses for a subset of scored targets. The local arm (C) measured 64 anchors in each of the two query contexts. The split arm (TC) used the first 64 reference measurements and the first 32 anchors per query context from the corresponding fixed, seeded orders. Local anchor targets had existing reference-bank measurements and were disjoint from the scoring targets. We scored all arms, including the no-additional-measurement baseline (S), on the same panel.

The baseline combined a frozen control-weighted source training mean *B*_0_ with a source-scaled, centered prediction from the prior-based F5 predictor. T used the source-fitted reference scale *s*_M_ and retained *B*_0_. For each query context in C, we centered each reference anchor response by the corresponding donor’s training mean. We calculated the residual after subtracting *B*_0_ and the scaled reference response from each local anchor response. We then added the mean anchor residual to *B*_0_ with weight *K*/(*K* + 16), where *K* is the number of local anchors. The resulting gene-wise offset was shared across scoring targets. Genes with no valid anchor coordinates retained their *B*_0_ values.

We fitted a nonnegative slope to the offset-adjusted local anchor responses using the centered reference anchor responses as predictors, and shrank it towards *s*_M_ with the same weight. A zero predictor sum of squares retained *s*_M_. When *s*_M_ was positive, we multiplied the original F5 scale by the ratio of the adjusted reference slope to *s*_M_. When *s*_M_ was zero, we retained the original F5 scale. TC used the same local adjustment with its allocated reference measurements. The shrinkage weights for C and TC were 0.80 and 2/3, respectively. The equal-budget anchor-mean comparator returned one response vector per query context by shrinking the local anchor mean towards *B*_0_.

### Prediction metrics and statistical inference

We defined Skill as

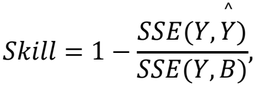

using the same scoring targets and gene mask in the numerator and denominator.

| **Evaluation** | **Reference prediction *B*** |
|---|---|
| **Context-OOD analyses (Figs. 2–4 and Table 1)** | Zero response |
| **Double-OOD measurement allocation (Fig. 5)** | Frozen control-weighted source training mean, *B*<sub>0</sub> |
| **Target-OOD development benchmark (Fig. 6 a-c)** | Global response mean from eligible outer-fold training data |
| **Out-of-panel K562 comparison with zero prediction (Fig. 6 e,f)** | Zero response |

In the main Core-6 comparison, family-level Skill pooled masked squared errors across the two queries within each family before taking the ratio. The family-macro score averaged the three family-level scores with equal weights. A difference in Skill relative to *s*^∗^*D* was computed by subtracting two zero-referenced Skill scores on the same scoring panel.

Perturbation discrimination score (PDS) was computed within each query context [39]. For each predicted response, we ranked the cosine distance to the corresponding observed response among the distances to all candidate observed responses in that context. We assigned midranks to ties and mapped the ranks to [0,1], with higher scores indicating better discrimination. Raw PDS used the response vectors directly. For centered PDS and centered Pearson correlation in the main Core-6 comparison, we subtracted each gene’s across-target mean separately from the predictions and observations. For the Feng perturbation-centroid Pearson measure, we subtracted the same observed across-target mean from predictions and observations, zeroed the direct-target coordinate and averaged the per-target correlations across genes.

For split-half scoring, we estimated gene weights from Welch statistics on half A and scored frozen predictions on half B. Weighted mean squared error divided weighted squared error by the sum of the weights. In the Context-OOD sensitivity analyses, weighted Skill relative to Zero used the weighted squared error of the zero-response prediction as its denominator. The strict Core-6 and Feng analyses used disjoint perturbed-cell and control-cell halves. Core-6 used 256 controls per half, and the Feng split was balanced within label and batch.

For the paired donor-budget and anchor contrasts, we used 2,000 target-level bootstrap draws with seed 20261007. Paired arms shared the same target weights within each draw. Where a target contributed to multiple matched queries, panels or seeds, its weight was shared across those contributions. The intervals describe uncertainty over targets conditional on the evaluated contexts and panels.

### Methods text for learned models

#### Learned models in Context-OOD

All models in Table 1 used the same three study-family folds. Each fold trained on four source contexts. No model read perturbation responses from the query family.

##### M5a

M5a is a ridge regression with eight input features. It directly predicts the response of one output gene to perturbation of one target. Three features use donor responses: (1) the mean donor response to the same target; (2) this mean multiplied by a cross-family agreement score; and (3) the mean donor response to the eight targets most similar in Gene Ontology annotation. The agreement score ranges from 0 to 1 and is higher when donor families show more similar responses to that target. The other five features use control cells from the query context: the mean, variance and detection rate of the output gene, the mean expression of the target gene, and an indicator of whether the target gene was measured.

For training, each of the four source contexts served once as a pseudo-query. Its donor features came from the other three source contexts, and its control features came from its own control cells. For each target in each pseudo-query, we randomly sampled 128 output genes, excluding the target gene (seed 0). We standardized the features and set the ridge penalty to 1. For prediction, donor features came from all four source contexts and control features came from the held-out query context. We scored the model output without further scaling.

##### Ridge

The Table 1 Ridge model used all 36 features of the same donor-evidence table, the same gene sampling and the same penalty. In addition to the M5a inputs other than the agreement feature, these features summarize donor variability, differential expression, cell counts and genomic position. Features for each pseudo-query excluded its entire study family, so they came from two source contexts in training and four at prediction. Ridge was trained on source responses computed from at most 32 perturbed cells per target; M5a was trained on full-cell source responses.

##### scGPT

We fine-tuned the whole-human pretrained scGPT checkpoint separately for each fold. The input was the mean of 512 control cells from a source context, and the output was that mean plus the measured response (log1p CP10K). Training used 8,892 source target–context pairs, 15 epochs, Adam (learning rate 10⁻⁴), batch size 8, gradient clipping at 1.0 and one seed per fold. Each step sampled 1,536 genes and always included the perturbed gene. For prediction, the model received the mean of 512 query control cells, and we subtracted this mean from the output. The scGPT vocabulary covered 6,391 of 6,394 output genes and all but one target. The missing genes and target were filled with the mean training response for each gene.

##### STATE

We trained a State Transition model from scratch for each fold; no pretrained weights were loaded. Training used single cells from the four source contexts, with 512 control cells per context and 5–32 perturbed cells per target. Targets were one-hot encoded and no cell embedding was used. Cell sets contained 64 cells, sampled with replacement when fewer were available. The network had an eight-layer transformer (hidden size 128, four attention heads), all weights were trainable, and the loss was the energy distance. We trained for 4,000 steps with Adam (learning rate 10⁻³, 64 cell sets per step, gradient clipping at 10, seed 42). The prediction for a target was the mean predicted cell minus the mean query control cell, averaged over three inference seeds. Table 1 reports these outputs without removing their mean across targets.

#### Learned models in Target-OOD

##### Full Fusion (F5r)

F5r uses the official Full Fusion architecture [18] with our outer and inner target folds. Inputs were 29 prior channels for the target and the query context’s control profile (6,544 of 6,550 genes available). Each channel was standardized using the rows being fitted; missing channels were masked. The model had eight gated transformer layers (width 100, ten attention heads) followed by an output network with two hidden layers of 400 units. The training loss was the mean Euclidean distance between predicted and measured responses, plus reconstruction terms for the prior channels (weight 9.41) and control profile (weight 9.56). We used Adam (learning rate 5.28 × 10⁻⁴), batch size 32, dropout 0.084, five warm-up epochs and gradient clipping at 1.0.

In each outer fold, three inner fits stopped early (maximum 75 epochs, patience 25). We then refitted on all outer-training targets for the median best inner epoch (19, 21, 42, 27 and 41 epochs for folds 0–4). Five seeds were trained per fold and their predictions were averaged. Architecture settings were the published values and were not tuned here.

##### Direct Ridge

Direct Ridge was fitted separately in each context, with an unpenalized intercept. It used the 29 prior channels and their availability masks. The penalty was chosen from 0.001, 0.01, 0.1, 1, 10 and 100 using inner target folds; 1 was selected in every outer fold. This is a different model from the Table 1 Ridge.

##### Prior-kNN

Similarity was the cosine computed over prior channels available for both targets. The prediction was a similarity-weighted mean of measured responses from positively similar training targets in the query context. The number of neighbours was chosen from 1, 4, 8, 16, 32 and 64 using inner folds; 32 was selected in every outer fold. Queries without a valid neighbor received the within-context training mean.

##### PIE

We trained the PIE architecture from random initialization to predict response differences. One model per outer fold and seed was trained jointly on four contexts for 5,000 steps (AdamW, learning rate 10⁻⁴, effective batch size 128, gradient clipping at 10). We used the final checkpoint and averaged five seeds. Same-target response evidence was masked in both training and prediction. Same-context evidence came only from training targets.

##### GEARS

We trained official GEARS 0.1.2 separately for each outer fold and context with its default settings (hidden size 64, 20 epochs, learning rate 10⁻³, batch size 32, weight decay 5 × 10⁻⁴). Inputs were one mean control profile per context and one mean perturbed profile per training target. A random 10% of training targets was used to select the best epoch. The 79 queries whose target was absent from the GEARS graph received the mean training response.

#### F5 in Double-OOD

The Double-OOD F5 model used the Full Fusion architecture and optimizer settings above, but with 22 prior channels. We removed the seven single-cell-model channels computed from HepG2 cells in the Nadig study. For each of the 15 folds, the model was trained on the four source contexts, excluding all evaluation targets. Source responses used at most 32 cells, with at least 10 cells required. Training ran for 75 epochs with one model seed (20261112) and no early stopping. The prediction for a target was the mean of the model’s predictions for the four source contexts; query controls were not used by F5. The five seeds in this analysis refer to the random selection of added measurements, not to model training.

#### Target responsiveness and out-of-panel K562 evaluation

For Target-OOD responsiveness, we split perturbed cells into disjoint halves and used the same full non-targeting control pool for both halves. Development queries required at least 20 perturbed cells for this analysis. We defined half-A signal-to-noise ratio as (*Z*_A_ − *N*_A_)/*N*_A_ , where *Z*_A_ was the masked half-A response energy and *N*_A_ included the estimated sampling variances of the perturbed-cell and shared control means. The strata were *R*0 = (−∞, 0], *R*1 = (0,1), *R*2 = [1,3) and *R*3 = [3, ∞). The prespecified responsive subset comprised queries with *SNR*_A_ ≥ 1 . We scored frozen predictions against half B and calculated a bound on the contribution of shared-control sampling noise.

The out-of-panel evaluation used targets from the same Replogle K562 genome-wide screen that supplied the development K562 data. Of 7,478 targets outside the development panel, 11 had fewer than ten eligible cells and 144 lacked an exact-symbol match to the frozen priors. The remaining 7,323 targets were evaluated on the common 6,550-gene axis. Predictions were generated with the frozen development pipeline before the out-of-panel scoring responses were accessed. This evaluation measured generalization to held-out targets within the same screen.

#### Analysis freezing

The X-Atlas source-only scale and predictions, the Core-6 donor-budget analysis plan, the X-Atlas anchor analysis, and the Double-OOD measurement layouts and predictions had analysis-specific freeze records. The corresponding receipts recorded SHA-256 hashes for the inputs, axes, settings or predictions covered by each freeze. In the Double-OOD depth analysis, prediction hashes were checked before scoring responses were loaded. The Target-OOD development archive recorded the response, fold, prior and query manifests and the component losses used for scoring. The TeloHAEC and Feng analyses were retrospective. Split-half rescoring of archived predictions was treated as a sensitivity analysis.

### Data availability

The source datasets are available through GEO for Nadig (GSE264667) and Schnitzler (GSE210681), SRA and the authors’ processed-data release for Replogle (PRJNA831566), the X-Atlas/Orion release, and ENA for Feng (PRJEB81502). The Replogle release supplies both the development K562 data and the out-of-panel K562 targets.

